# Structural and Molecular Remodeling of the Left and Right Ventricles in Diet-Induced Obesity: Implications for Arrhythmia Susceptibility

**DOI:** 10.64898/2026.12.04.771482

**Authors:** Md Mizanur Rahman, Kelly A. Aromolaran, Ademuyiwa S. Aromolaran

## Abstract

**Background:** Diet-induced obesity contributes to an increased risk of fatal cardiac arrhythmias. The extent and nature of adverse structural and molecular remodeling in the left and right ventricles, relevant to electrical instability, remain unknown.

**Objective:** To investigate whether high fat diet (HFD) feeding induces adverse and distinct structural and molecular remodeling of the left and right ventricles in guinea pigs.

**Methods:** Molecular, biochemical, histological, and ultrastructural analyses were performed in male and female guinea pigs to characterize ventricular remodeling. Complementary analyses of epicardial adipose tissue (EAT)-conditioned media from patients with heart failure and nonfailing donors were conducted to assess metabolism-related and inflammatory mediators.

**Results:** High-fat diet (HFD) feeding increased CD36 expression in the left ventricle (LV) but decreased it in the right ventricle (RV), whereas mitochondrial and sarcomeric abnormalities were more pronounced in the LV. Myeloperoxidase activity increased in the RV but not in the LV. Reductions in KCNQ1/KCNE1 and increases in the phospholamban/SERCA2a ratio were greater in the RV while the relative connexin 43 Tyr265 phosphorylation decreased significantly only in the LV. These changes were accompanied by alterations in leukotriene B4 (LTB4)- and interleukin-6 (IL-6)-related signaling. Complementary analyses of EAT secretomes revealed higher levels of leukotriene-related mediators, IL-6, and soluble IL-6R in patients with heart failure than in nonfailing donors, whereas soluble gp130 was higher in nonfailing donors.

**Conclusion:** HFD feeding revealed chamber-specific metabolic remodeling, identifying candidate substrates relevant to ventricular arrhythmia susceptibility. These findings may have profound implications for the development of novel antiarrhythmic therapies.

## INTRODUCTION

Cardiac arrhythmias contribute substantially to cardiovascular morbidity and are a major mechanism underlying sudden cardiac death (SCD) worldwide^1^. Ventricular arrhythmias (VAs) account for a substantial proportion of SCD cases and remain an important clinical challenge^2, 3^. The growing global burden of obesity and metabolic disorders has heightened the concern regarding cardiometabolic contributions to ventricular electrical instability^4^. Clinical studies have demonstrated that obesity is associated with QTc prolongation, increased QT dispersion, and electrophysiological abnormalities linked to increased arrhythmia susceptibility^5^. Collectively, these observations highlight the importance of metabolic dysfunction as a potential contributor to adverse electrical remodeling and ventricular arrhythmogenesis.

High-fat diet (HFD) exposure disrupts myocardial lipid homeostasis, promoting excessive lipid uptake and ectopic lipid accumulation within cardiomyocytes^6–8^. Lipid overload can impair mitochondrial fatty acid oxidation and metabolic flexibility, contributing to mitochondrial ultrastructural abnormalities and increased production of reactive oxygen and nitrogen species^7^. Mitochondrial dysfunction and oxidative stress may compromise antioxidant defenses and adversely affect ion-channel function, intracellular calcium handling, and myocardial structural integrity, all of which are important determinants of electrical stability^9^. Sustained metabolic stress can also activate inflammatory and profibrotic signaling pathways, promoting interstitial fibrosis and structural remodeling that increase electrical heterogeneity and favor the development of arrhythmogenic substrates^10^.

Importantly, the left ventricle (LV) and right ventricle (RV) differ in their physiological characteristics and may exhibit distinct metabolic, inflammatory, and electrophysiological responses to chronic stress^11^. However, the extent and nature of chamber-specific structural and molecular remodeling following prolonged HFD exposure remain poorly characterized. This knowledge gap is particularly relevant because lipid-derived inflammatory mediators may influence cardiac ion-channel activity and calcium regulation, potentially contributing to ventricular electrical instability^12, 13^.

Our previously published electrophysiological studies demonstrated that HFD-fed guinea pigs exhibited QTc prolongation and increased susceptibility to complex ventricular tachyarrhythmias compared with low-fat diet (LFD)-fed controls ^14^. These observations provide a functional rationale for investigating the structural and molecular changes associated with HFD exposure. However, the metabolic, inflammatory, and molecular alterations that may contribute to these electrophysiological abnormalities remain incompletely understood, particularly with respect to differences between the LV and RV.

Accordingly, this study investigated structural and molecular remodeling in the LV and RV of male and female guinea pigs following 100 days of HFD feeding.

We integrated histological and ultrastructural assessments with analyses of lipid metabolism, oxidative injury, inflammation, fibrosis, and proteins involved in cardiac excitability, repolarization, gap-junction coupling, and intracellular calcium regulation, including Nav1.5, KCNQ1/KCNE1, connexin 43, and phospholamban/SERCA2a. As a complementary translational component, we examined metabolism-related and inflammatory mediators in epicardial adipose tissue (EAT)-conditioned media from patients with heart failure and nonfailing donors.

Building on our previous studies demonstrating increased ventricular arrhythmia susceptibility following HFD exposure and proarrhythmic electrophysiological effects associated with LTB4 and IL-6 signaling^14^, this study sought to characterize the accompanying structural, metabolic, inflammatory, and electrical-protein alterations in the left and right ventricles. Complementary analyses of human heart failure-derived epicardial adipose tissue secretomes were performed to examine the translational relevance of leukotriene- and IL-6-associated inflammatory pathways.

Together, these analyses were designed to characterize shared and chamber-specific remodeling patterns and identify candidate molecular substrates potentially relevant to ventricular arrhythmia susceptibility.

## MATERIALS AND METHODS

### A detailed version of the Methods is available in the *Supplemental Material*

#### Animals, Diets and Animal Care

Guinea pigs (male/female; 200–250 g) were purchased from Charles River Laboratories (Wilmington, MA). Control guinea pigs were fed, ad libitum, a low-fat diet (LFD, Research Diets Inc., New Brunswick, NJ, USA) having the following composition (in kcal%): 10 fat, 70 carbohydrates, 20 protein, and 2,300 corn starch. The HFD (in which corn starch was replaced with 1014 kcal% sucrose), had, the following composition (in kcal%): 45 fat, 35 carbohydrates, and 20 protein. The HFD was calorically rich (4.21kcal/g *vs* 3.49kcal/g for LFD) due to its higher fat content.

HFD consisted of saturated and unsaturated free fatty acids, which provided 31.4% and 68.6% of the fat-derived calories, mostly from lard^15^. LFD and HFD were freshly prepared daily, and guinea pigs were maintained on their respective diets for 100 days (∼14 weeks). Following the experimental protocol, hearts were harvested, and left ventricular (LV) and right ventricular (RV) tissues were collected, snap-frozen, and stored at −80°C until analysis. A portion of these tissues was preserved for histological and ultrastructural analyses.

#### Molecular, Biochemical, and Histological Analyses

LV and RV tissues were subjected to molecular, biochemical, histological, and ultrastructural analyses. Gene expression was assessed with quantitative real-time polymerase chain reaction (qRT-PCR) using gene-specific primers (*Supplemental Table 1*), whereas protein abundance was quantified with automated capillary-based Western blotting (ProteinSimple JESS) using antibodies listed in *Supplemental Table 2*. Metabolism-related and inflammatory mediators in guinea pig ventricular tissues and human epicardial adipose tissue (EAT)-conditioned media from patients with heart failure and nonfailing donors were quantified using commercially available colorimetric competitive enzyme-linked immunosorbent assay (ELISA) kits (Enzo Life Sciences, Farmingdale, NY, USA; *Supplemental Table 3*).

Transmission electron microscopy was performed to assess mitochondrial and sarcomeric ultrastructure. Oxidative stress and antioxidant defenses were evaluated by measuring malondialdehyde (MDA), nitric oxide (NO)-related products, advanced protein oxidation products (AOPPs), superoxide dismutase (SOD) activity, and catalase (CAT) activity in blood-derived samples and ventricular tissue homogenates, as applicable. Myeloperoxidase (MPO) activity was measured as an index of myocardial inflammation, and creatine kinase-MB (CK-MB) was assessed as a marker of myocardial injury. Histological analyses included hematoxylin and eosin, Sirius Red, and Masson’s trichrome staining to evaluate myocardial morphology and fibrosis.

#### Human Epicardial Adipose Tissue Collection and Secretome Analysis

Human EAT was obtained from healthy donors and patients with chronic nonischemic dilated cardiomyopathy undergoing heart transplantation at the University of Utah under Institutional Review Board-approved protocols. EAT explants (∼100mg) were washed, minced, and incubated in serum-free Medium 199 at 37 °C in 5% CO₂ for 24 hours. The resulting EAT-conditioned media were collected, pooled, filtered, and stored at −80°C until analysis. Protein concentrations were determined using a bicinchoninic acid (BCA) assay, and samples were normalized before the quantification of inflammatory mediators by enzyme-linked immunosorbent assay (ELISA). This study was conducted in accordance with the Declaration of Helsinki.

Donor characteristics are presented in *Supplemental Table 4*, and detailed tissue processing and, pooling procedures and experimental protocols are provided in the Supplemental Methods.

## Statistical Analysis

Data are presented as mean ± standard error of the mean (SEM). Statistical analyses were performed using Microsoft Excel and GraphPad Prism 10 (GraphPad Software, San Diego, CA, USA). Comparisons between two independent groups were conducted using an unpaired two-tailed Student’s t-test. One-way or two-way analysis of variance (ANOVA) was followed by Tukey’s post hoc test for multiple comparisons. P<0.05 was considered statistically significant.

## RESULTS

### Metabolic Characterization of High Fat Diet Guinea Pig Model

To assess HFD-associated myocardial pathology, heart tissue sections from high-fat diet (HFD)-fed guinea pigs and low-fat diet (LFD)-fed controls were examined using hematoxylin and eosin (H&E) staining (*Figure 1A*). LFD-fed animals exhibited relatively preserved myocardial architecture with minimal inflammatory cell infiltration. In contrast, HFD-fed guinea pigs displayed disrupted myocardial architecture, characterized by disorganization and separation of myocardial fibers, accompanied by increased inflammatory cell infiltration, consistent with adverse myocardial structural and inflammatory remodeling.

**Figure 1.**
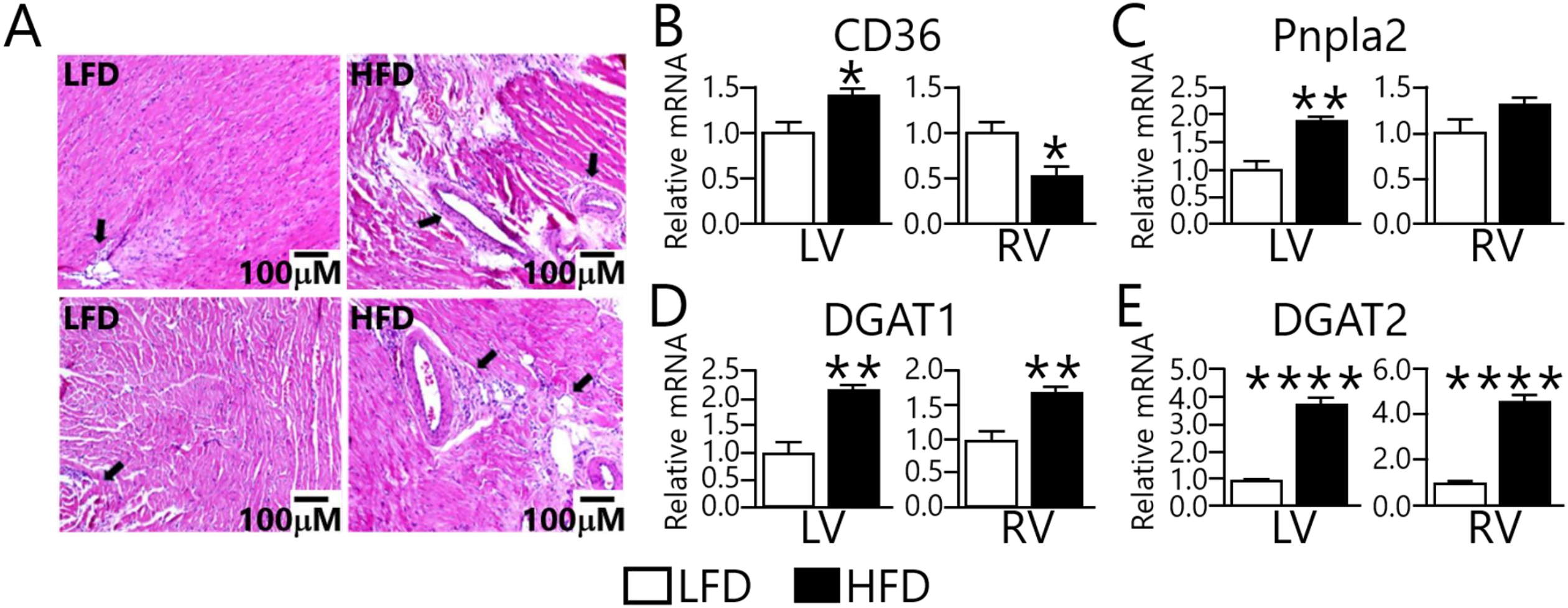
HFD alters ventricular architecture and lipid-handling gene expression. Male and female guinea pigs were fed an LFD or HFD for 100 days. (A) Representative hematoxylin and eosin (H&E)-stained ventricular tissue sections. (B–E) Relative mRNA expression of *CD36*, *PNPLA2*, *DGAT1*, and *DGAT2* in LV and RV tissues. Scale bars = 100μm. Sample sizes were n=6 per group for quantitative PCR and histological analyses. Data are presented as mean±SEM. Statistical significance is indicated as *P*<0.05 (*\*), P<0.01 (**), and P < 0.0001 (*\*\*\*).

We next assessed the effects of HFD on myocardial lipid uptake and storage and quantified the mRNA expression of the fatty acid transporter CD36, Pnpla2, and the lipid droplet-associated genes Dgat1 and Dgat2 in both LV and RV tissues (*Figures 1B-E*). In the LV, we found that CD36 and Pnpla2 mRNA expression was significantly increased (40% and 89%) in HFD-treated animals compared with LFD controls, consistent with enhanced fatty acid uptake in response to excessive lipid accumulation and/or oversupply. By contrast, CD36 expression was significantly reduced (46%), and Pnpla2 expression was lower in the RV of HFD animals relative to LFD controls (*Figures 1B and 1C*), suggesting chamber-specific regulation of fatty acid transport under metabolic stress. In parallel, the mRNA expression of the triglyceride-synthesizing enzymes Dgat1 and Dgat2 was significantly upregulated in both LV (113% and 357%) and RV (69% and 276%) tissues of HFD animals compared with LFD controls (*Figures 1D and 1E*).

### HFD-Induced Alterations in Ventricular Fatty Acid Metabolism

To investigate the effects of HFD feeding on myocardial fatty acid oxidation (FAO) and lipid mobilization, the mRNA expression of key lipid metabolism-related genes (*Pparα, Cpt1, Acadm, Acadl, Lipe,* and *Acox1*) was assessed in the LV and RV (*Figures 2A–F*). In the LV, *Pparα*, *Cpt1*, *Acadm*, and *Acox1* expression showed modest, nonsignificant reductions compared with LFD-fed controls, whereas *Acadl* expression was significantly increased by 34%. Notably, *Lipe* expression was markedly increased (by 400%) in the LV. In the RV, *Pparα*, *Cpt1*, *Acadm*, *Acadl*, and *Acox1* expression showed nonsignificant reductions, whereas *Lipe* expression was significantly increased by 301%. Collectively, these findings demonstrate pronounced upregulation of *Lipe* expression in both ventricles, accompanied by a significant increase in *Acadl* expression specifically in the LV, indicating alterations in the transcriptional profile of myocardial lipid metabolism following long term HFD exposure.

**Figure 2.**
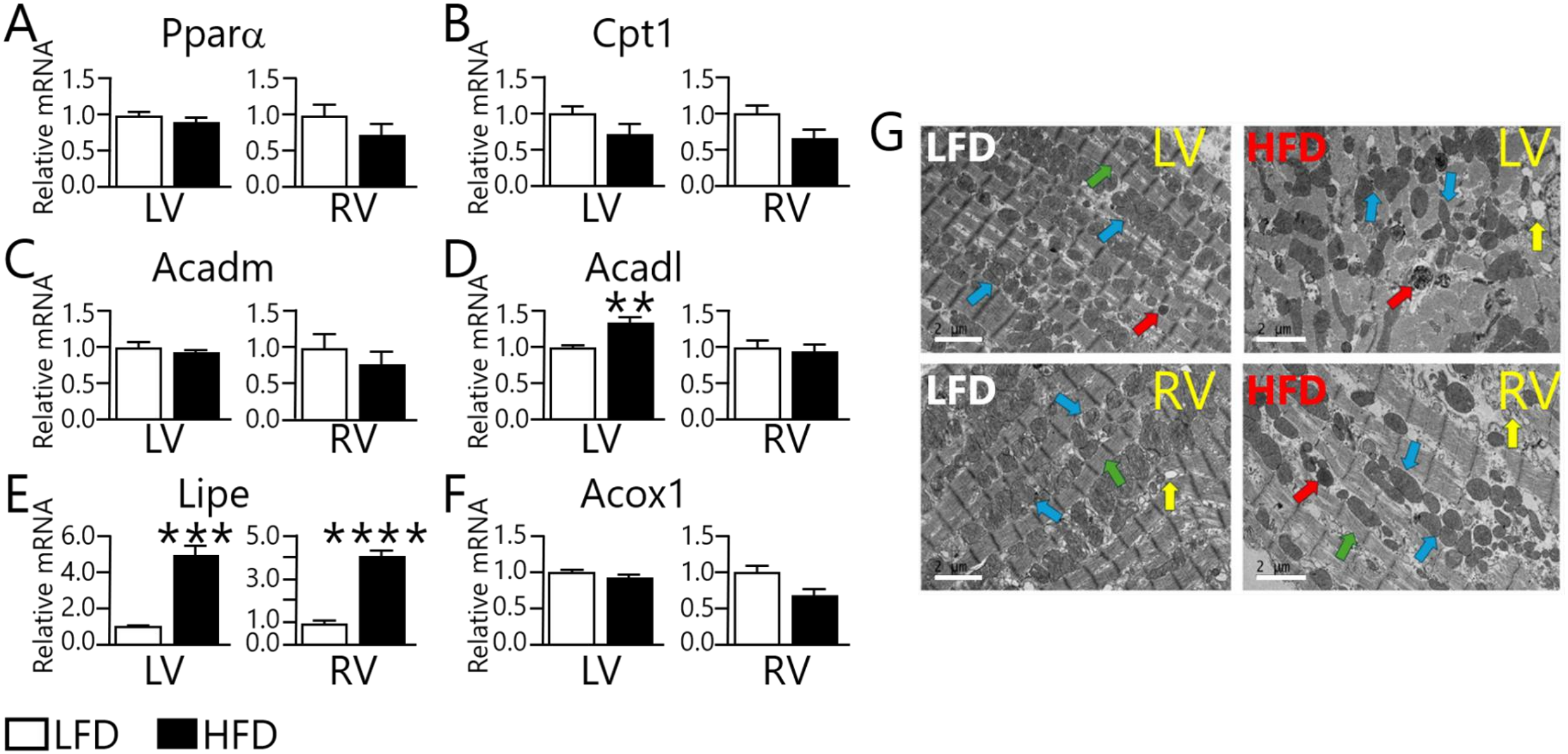
HFD alters fatty acid metabolism-related gene expression and ventricular ultrastructure. (A–F) Relative mRNA expression of *Pparα*, *Cpt1*, *Acadm*, *Acadl*, *Lipe*, and *Acox1* in LV and RV tissues from LFD- and HFD-fed guinea pigs. (G) Representative transmission electron micrographs of LV (*upper panels*) and RV (*lower panels*) myocardium. LFD-fed animals exhibit relatively preserved mitochondrial organization and sarcomeric architecture, whereas HFD-fed animals display altered mitochondrial morphology and distribution, accompanied by disruption of myofibrillar organization. These ultrastructural abnormalities appear more pronounced in the LV. Colored arrows indicate mitochondria (*blue*), sarcomeres (*green*), lysosomes (*red*), and lipid droplets (yellow). Scale bars=2μm. Sample sizes were n=6 per group for quantitative PCR and n=4 per group for transmission electron microscopy. Quantitative data are presented as mean±SEM. Statistical significance is indicated as *P<0.01 (*\*\**), P<0.001 (*\*\*\*), and *P*<0.0001 (****).

### HFD is Associated with Ventricular Ultrastructural Remodeling

Next, transmission electron microscopy was performed on LV and RV tissues from guinea pigs to evaluate diet-induced alterations in cardiac myocytes and mitochondrial ultrastructure. As illustrated in *Figure. 2G*, LFD-fed animals exhibited relatively well-preserved myocardial ultrastructure, characterized by regularly organized sarcomeres and mitochondria aligned between myofibrils (*Figure 2G, left panels*). In contrast, HFD-fed animals displayed ultrastructural abnormalities in both ventricles, including altered mitochondrial morphology and organization, disruption of sarcomeric architecture, and the presence of intracellular vesicular structures (*Figure 2G, right panels*). These abnormalities appeared more pronounced in the LV, where mitochondrial disorganization and loss of normal myofibrillar organization were particularly evident. Together, these observations suggest that HFD feeding is associated with ventricular ultrastructural remodeling, with potentially greater morphological disruption in the LV than in the RV.

### Impact of HFD on Ventricular Leukotriene B4 pathway-associated markers

We have previously^14^ shown that LTB4 promotes profound cellular arrhythmogenesis (spontaneous beats and early afterdepolarizations), severely depresses the rapidly activating delayed rectifier K current (*I_Kr_*) density in HEK293 cells and guinea pig ventricular myocytes, and a significantly prolongs the QT interval; however, this can be prevented with LTB4R inhibition. To further understand the LTB4 signaling (*Figure 3A*) molecular signature in the heart, we assessed the altered expression of key enzymes and receptors in the LV and RV. HFD feeding significantly increased *Alox5* mRNA expression by approximately 145% in the LV and 149% in the RV (*Figure 3B*). In contrast, *Lta4h* expression increased non-significantly by approximately 32% in the LV but decreased significantly by 41% in the RV (*Figure 3C*). Expression of *Ltb4r1*, encoding the BLT1 receptor, increased significantly by approximately 56% and 105% in the LV and RV, respectively (*Figure 3D*). Similarly, expression of *Ltb4r2*, encoding the BLT2 receptor, increased significantly by approximately 260% and 236% in the LV and RV, respectively (*Figure 3E*).

**Figure 3.**
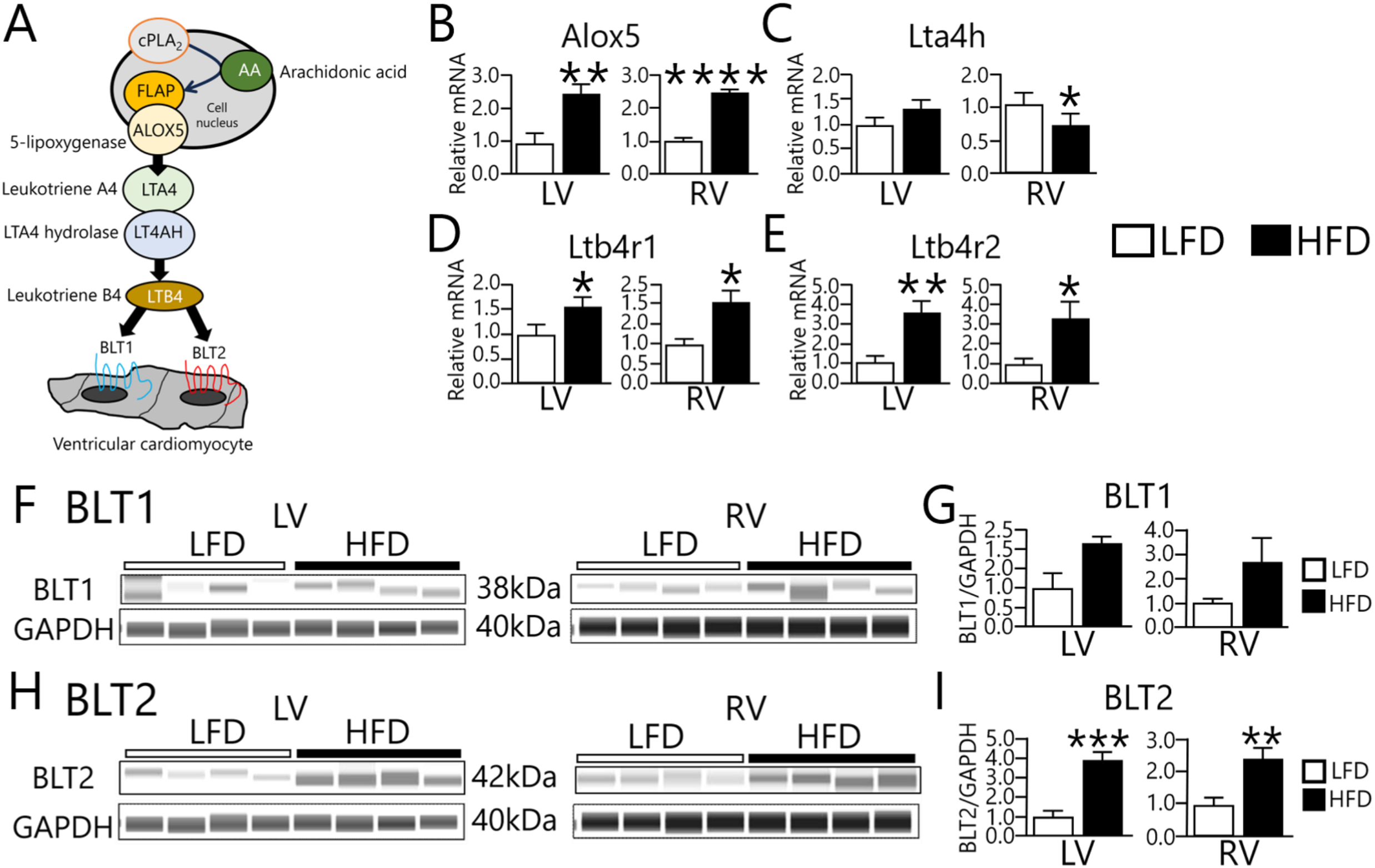
HFD alters ventricular LTB4 biosynthetic and receptor-associated markers. (A) Schematic illustration of the leukotriene B4 (LTB4) biosynthetic pathway and its receptors. (B–E) Relative mRNA expression of *Alox5*, *Lta4h*, *Ltb4r1*, and *Ltb4r2* in left ventricular (LV) and right ventricular (RV) tissues from LFD- and HFD-fed guinea pigs. (F–I) Representative automated capillary-based immunoblots and corresponding quantification of BLT1 and BLT2 protein abundance in both ventricles. Sample sizes were n=6 per group for quantitative PCR and n=4 per group for protein analysis. Quantitative data are presented as mean±SEM. Statistical significance is indicated as *P*<0.05 (\**), P<0.01 (**),* and *P*<0.0001 (****).

To determine whether HFD-associated changes in LTB4 receptor gene expression were accompanied by corresponding alterations in protein abundance, we next quantified BLT1 and BLT2 protein levels in LV and RV tissues using Western blot analysis. BLT1 protein abundance increased numerically by ∼115% in the LV and 170% in the RV, although neither change reached statistical significance (*Figures 3F and 3G*). In contrast, BLT2 protein abundance increased significantly by approximately 298% in the LV and 144% in the RV (*Figures 3H and 3I*). Collectively, these data demonstrate significant alterations in LTB4 pathway-associated gene expression in both ventricles, accompanied by increased BLT2 protein abundance, suggesting that HFD feeding is associated with the remodeling of ventricular LTB4-related signaling components.

### HFD Increases Ventricular Oxidative Injury and Impairs Antioxidant Defenses

To investigate HFD-associated oxidative and nitrosative stress, malondialdehyde (MDA), nitric oxide (NO)-related products, advanced oxidation protein products (AOPPs), superoxide dismutase (SOD) activity, and catalase activity were assessed in LV and RV tissues and serum from guinea pigs. HFD feeding significantly increased myocardial MDA levels by 39% in the LV and 36% in the RV compared with LFD-fed controls (*Figure 4A*). Similarly, myocardial NO-related measurements increased significantly by 39% in the LV and 74% in the RV (*Figure 4B*). In contrast, myocardial SOD activity decreased significantly by 48% in the LV and 55% in the RV (*Figure 4C*). AOPP levels were significantly elevated in both the LV (30%) and RV (48%), indicating increased oxidative protein modification (*Figure 4D*). Consistent with the reduction in SOD activity, myocardial catalase activity decreased significantly by 54% in the LV and 61% in the RV (*Figure 4E*).

**Figure 4.**
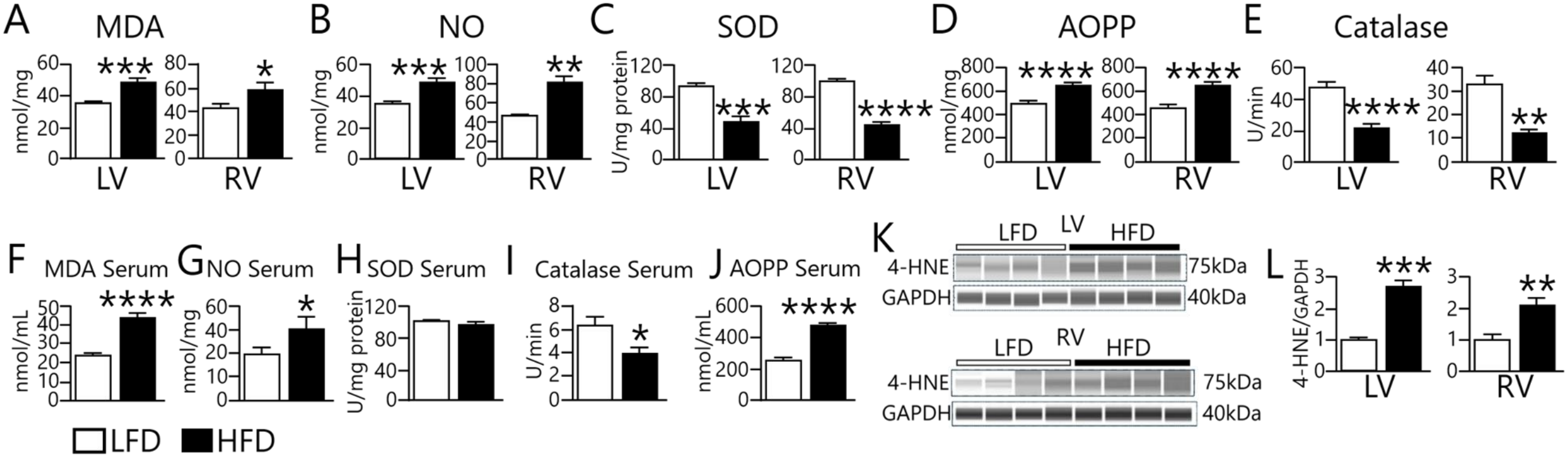
HFD increases oxidative-injury markers and reduces ventricular antioxidant defenses. (A–E) Myocardial malondialdehyde (MDA), nitric oxide (NO)-related products, SOD activity, AOPPs, and catalase activity in left ventricular (LV) and right ventricular (RV) tissues from LFD- and HFD-fed guinea pigs. (F–J) Corresponding serum measurements of MDA, NO-related products, SOD activity, catalase activity, and AOPPs. (K–L) Representative automated capillary-based immunoblots and corresponding quantification of 4-hydroxynonenal (4-HNE)-modified proteins in both ventricles. Quantitative data are presented as mean ± SEM. Statistical significance is indicated as *P*<0.05 (\**), P<0.01 (**), P<0.001 (\*\*\**), and *P*<0.0001 (****).

We next evaluated whether these myocardial alterations were accompanied by systemic changes; the corresponding biochemical markers were assessed in serum. HFD feeding significantly increased serum MDA levels by 75.2% and NO-related measurements by 53.3% compared with LFD-fed controls (*Figures 4F–G*). Serum SOD activity remained statistically unchanged, whereas catalase activity decreased significantly by 35%. In contrast, AOPP levels increased significantly by 84% following HFD feeding (*Figures 4H–J*).

To further characterize myocardial lipid peroxidation-associated injury, 4-hydroxynonenal (4-HNE)-modified proteins were evaluated using Western blot analysis (*Figure 4K*). HFD feeding significantly increased 4-HNE-associated protein abundance by 170% in the LV and 112% in the RV compared with LFD controls (*Figure 4L*). Together, the findings demonstrate that HFD feeding is associated with increased myocardial lipid peroxidation and oxidative protein modification, accompanied by diminished enzymatic antioxidant defenses in both ventricles. The corresponding serum alterations provide additional evidence of systemic oxidative stress following HFD exposure.

### HFD Increases Systemic and Ventricular Inflammatory Markers and Circulating CK-MB

To examine HFD-associated inflammatory remodeling, myeloperoxidase (MPO) activity was assessed in LV and RV tissues and serum. Compared with LFD-fed controls, HFD feeding significantly increased myocardial myeloperoxidase (MPO) activity by 54% in the LV and 162% in the RV (*Figure 5A*). Consistent with these myocardial changes, serum MPO activity increased significantly by 296.7% in HFD-fed guinea pigs (*Figure 5B*). In addition, we found that the biochemical marker of myocardial injury, i.e., serum creatine kinase-MB (CK-MB), was significantly elevated by 107% following HFD feeding (*Figure 5C*).

**Figure 5.**
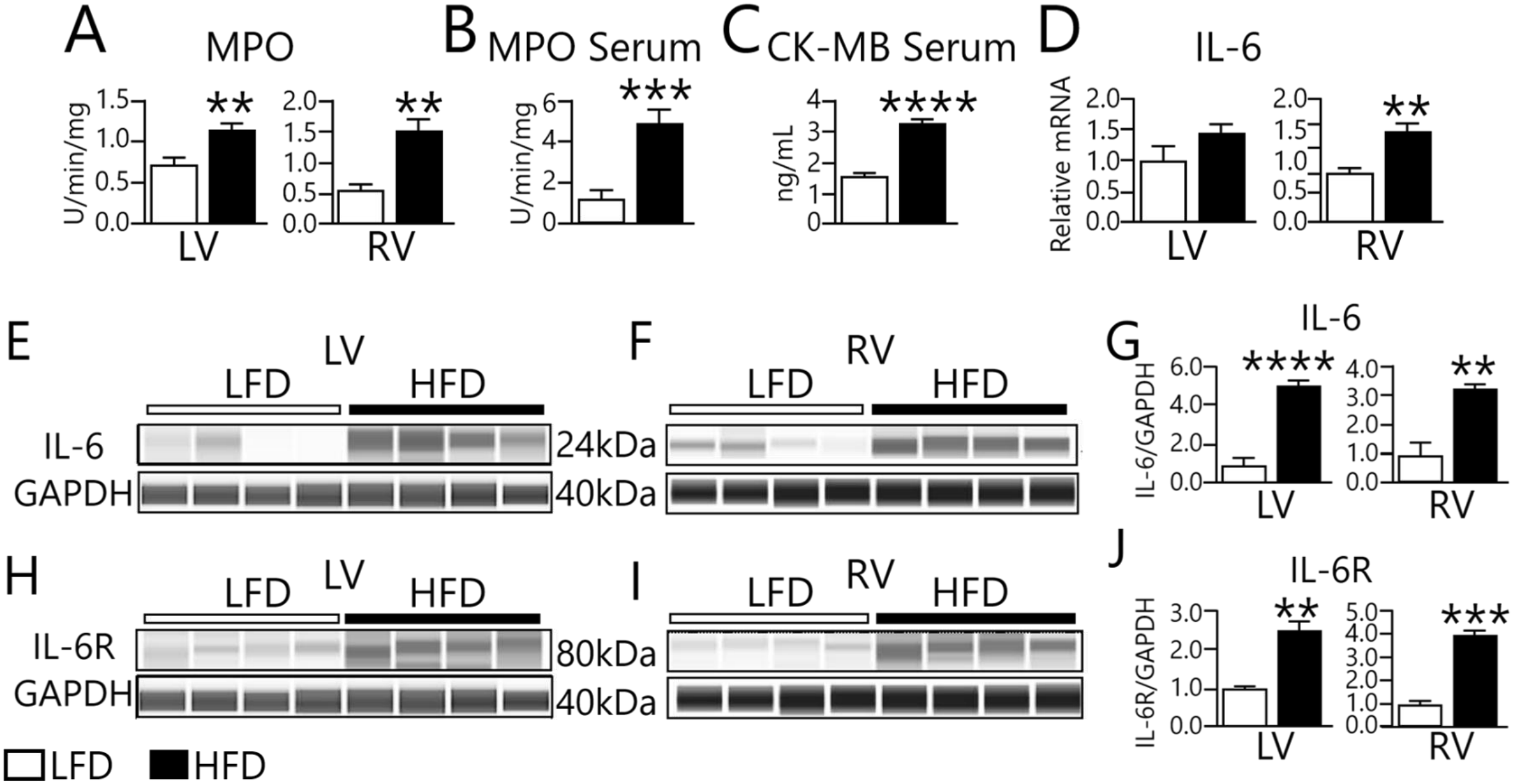
HFD increases inflammatory markers and myocardial IL-6/IL-6R abundance. (A–B) MPO activity in LV and RV tissues and serum from LFD- and HFD-fed guinea pigs. (C) Serum CK-MB levels. (D) Relative *Il6* mRNA expression in LV and RV tissues. (E–G) Representative automated capillary-based immunoblots and corresponding quantification of IL-6 protein abundance in both ventricles. (H–J) Representative automated capillary-based immunoblots and corresponding quantification of IL-6R protein abundance in both ventricles. Sample sizes were n=6 per group for biochemical assays and quantitative PCR and n=4 per group for protein analysis. Data are presented as mean±SEM. Statistical significance is indicated as *P*<0.05 (\**), P<0.01 (**), P<0.001 (\*\*\**), and *P*<0.0001 (****).

To further characterize HFD-induced ventricular inflammatory remodeling, we assessed the expression of interleukin-6 (IL-6) and its receptor (IL-6R). *Il6* mRNA expression increased by 43% in the LV and significantly increased by 83% in the RV of HFD-fed guinea pigs compared with LFD controls (*Figure 5D*). At the protein level, IL-6 abundance increased significantly by 398% in the LV and 233% in the RV (*Figures 5E–G*). Similarly, IL-6R protein abundance was significantly elevated by 240% in the LV and 290% in the RV following HFD feeding (*Figures 5H–J*). Taken together, these findings demonstrate that HFD feeding is associated with increased systemic and myocardial inflammatory markers, accompanied by significant upregulation of IL-6 and IL-6R protein abundance in both ventricles. The accompanying elevation of circulating CK-MB further provides additional biochemical evidence of HFD-associated myocardial injury.

### HFD Increases Ventricular Collagen Deposition and Fibrotic Remodeling

Next, we assessed collagen deposition and fibrosis in LV and RV tissue from HFD and LFD sections (*Figures 6A–B*). Quantitative analysis of Sirius Red staining revealed significant increases in the fibrotic area of both ventricles following HFD feeding, with increases of approximately 297.8% in the LV and 253.4% in the RV compared with low-fat diet (LFD)-fed controls (*Figure 6C*). Masson’s trichrome staining similarly showed greater fibrotic areas in HFD-fed animals, with increases of approximately 763% in the LV and 250% in the RV; however, neither change reached statistical significance (*Figure 6D*). To further examine the cellular and molecular changes associated with myocardial fibrosis, *Tgf-β* mRNA expression was assessed in both ventricles. HFD feeding significantly increased *Tgf-β* expression by approximately 140% in the LV, whereas its expression in the RV was not significantly altered (*Figure 6E*).

**Figure 6.**
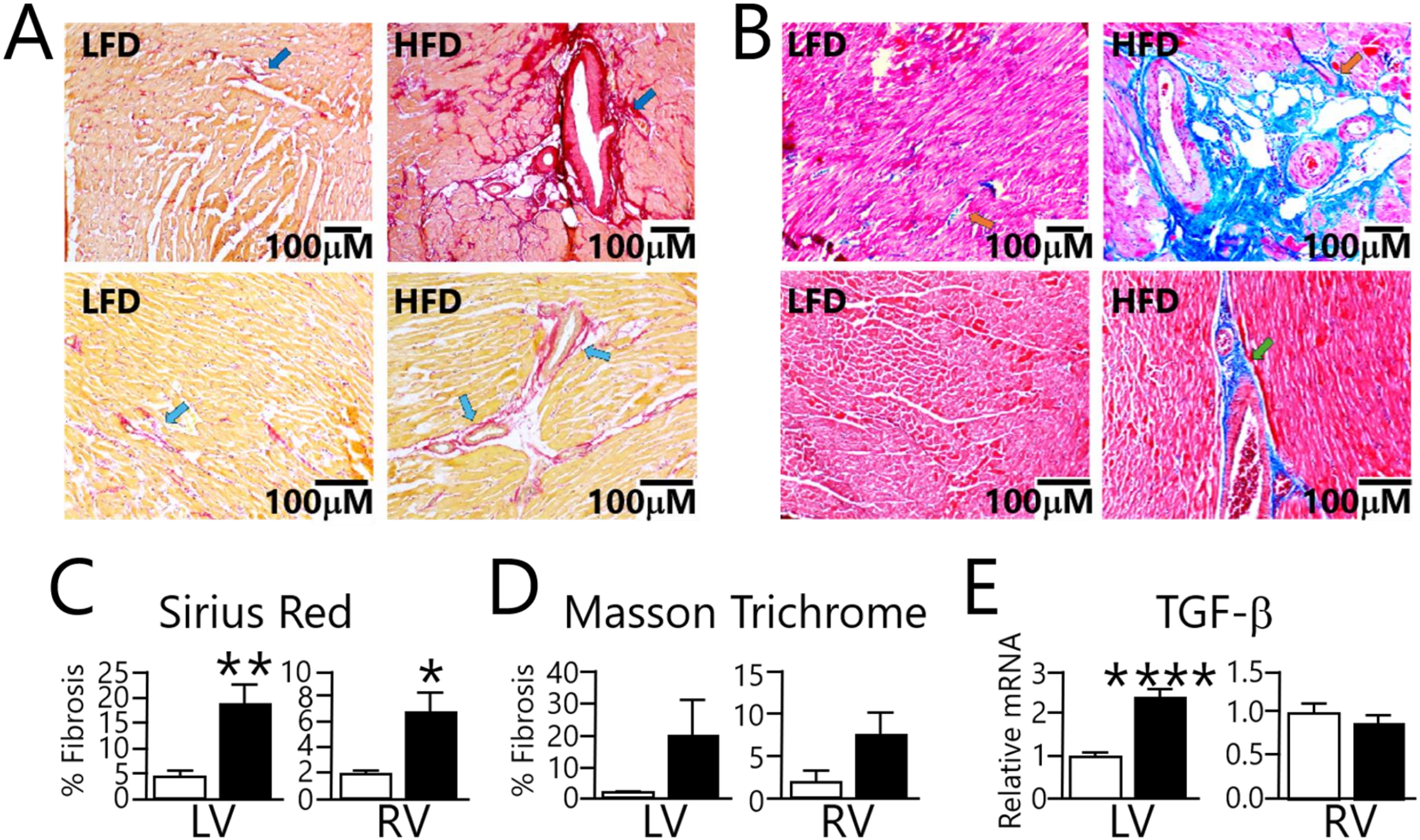
HFD is associated with ventricular collagen accumulation and fibrosis. (A–B) Representative Sirius Red (A) and Masson’s trichrome (B) staining of ventricular tissue sections from LFD- and HFD-fed guinea pigs. (C–D) Quantification of collagen deposition in LV and RV tissues using Sirius Red (C) and Masson’s trichrome (D) staining. (E) Relative *Tgf-β* mRNA expression in LV and RV tissues. Sample sizes were n=6 per group for histological and quantitative PCR analyses. Data are presented as mean±SEM. Statistical significance is indicated as *P*<0.05 (\**), P<0.01 (**), P<0.001 (\*\*\**), and *P*<0.0001 (****).

### HFD alters ventricular ion-channel and gap-junction protein abundance

We used Western blot assays to assess the impact of HFD on proteins involved in ventricular excitability, repolarization, and intercellular electrical coupling. We assessed the abundance of Nav1.5, KCNQ1, KCNE1, and connexin 43 (Cx43), together with Cx43 phosphorylation at tyrosine 265 (Tyr265)^16, 17^ in LV and RV tissues using automated capillary-based Western blot analysis (*Figure 7A & Figure 7B*). HFD feeding significantly reduced Nav1.5 (*Figures 7C and 7D*) protein abundance by ∼54% in the LV and 58% in the RV compared with LFD-fed controls. KCNQ1 abundance decreased by 21% in the LV, whereas a significant reduction of 60% was observed in the RV (*Figures 7C and 7E*). In contrast, KCNE1 protein abundance was significantly reduced in both ventricles, decreasing by 39% in the LV and 93% in the RV (*Figure 7C & Figure 7F*). Total Cx43 protein abundance was significantly reduced following HFD feeding, with decreases of 36.4% in the LV and 45.5% in the RV (*Figure 7G*). The ratio of Tyr265-phosphorylated Cx43 to total Cx43 was significantly reduced by 24.6% in the LV compared with an 8.7% reduction in the RV (*Figure 7H*).

**Figure 7.**
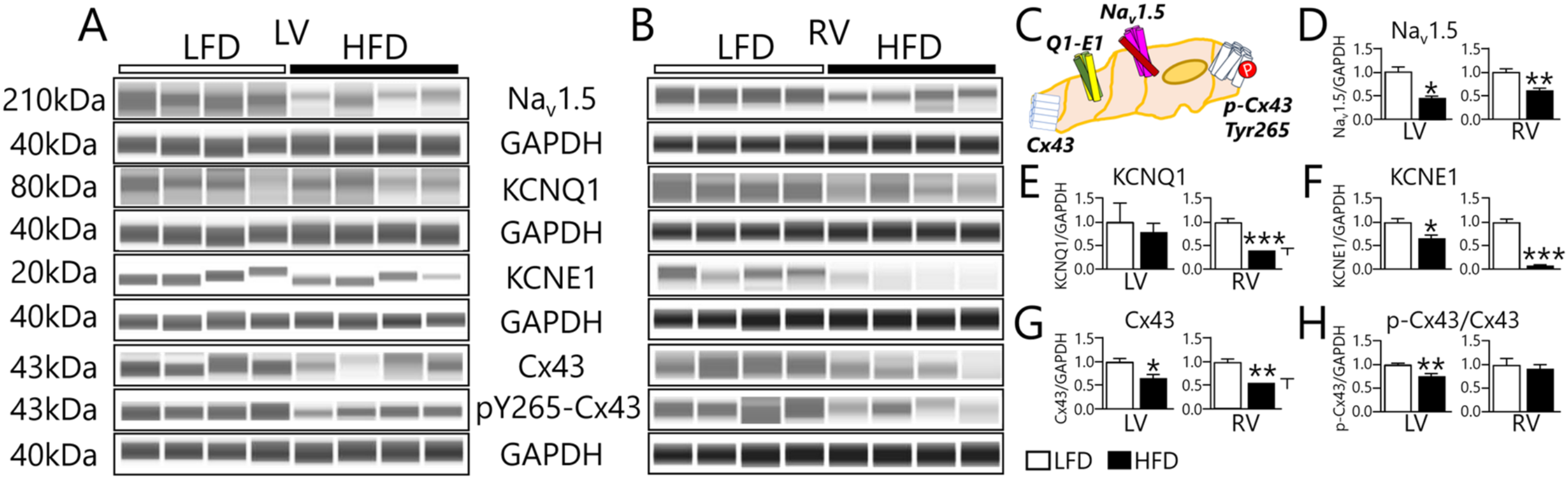
HFD remodels ventricular ion-channel and Cx43 protein abundance. (A–B) Representative automated capillary-based immunoblots of Na_v_1.5, KCNQ1, KCNE1, Cx43, pY265-Cx43, and GAPDH in LV and RV tissues from LFD- and HFD-fed guinea pigs. (C) Schematic illustration of the localization of Na_v_1.5, KCNQ1/KCNE1, and Cx43 in ventricular cardiomyocytes, including pY265-Cx43. (D–H) Corresponding quantification of Na_v_1.5, KCNQ1, KCNE1, total Cx43, and the pY265-Cx43/total Cx43 ratio in LV and RV tissues. Sample sizes were n=4 per group. Sample size was n=4 per group. Data are presented as mean±SEM. Statistical significance is indicated as *P*<0.05 (\**), P<0.01 (**),* and *P<0.001 (\*\*\**).

### HFD remodels ventricular PLN–SERCA2a regulatory balance

We evaluated the diet-associated alterations in proteins involved in intracellular Ca regulation, such as phospholamban (PLN), phosphorylated PLN (p-PLN), and sarcoplasmic/endoplasmic reticulum Ca-ATPase 2a (SERCA2a), in LV and RV LFD and HFD tissues using automated capillary-based Western blot analysis (*Figures 8A–B*).

**Figure 8.**
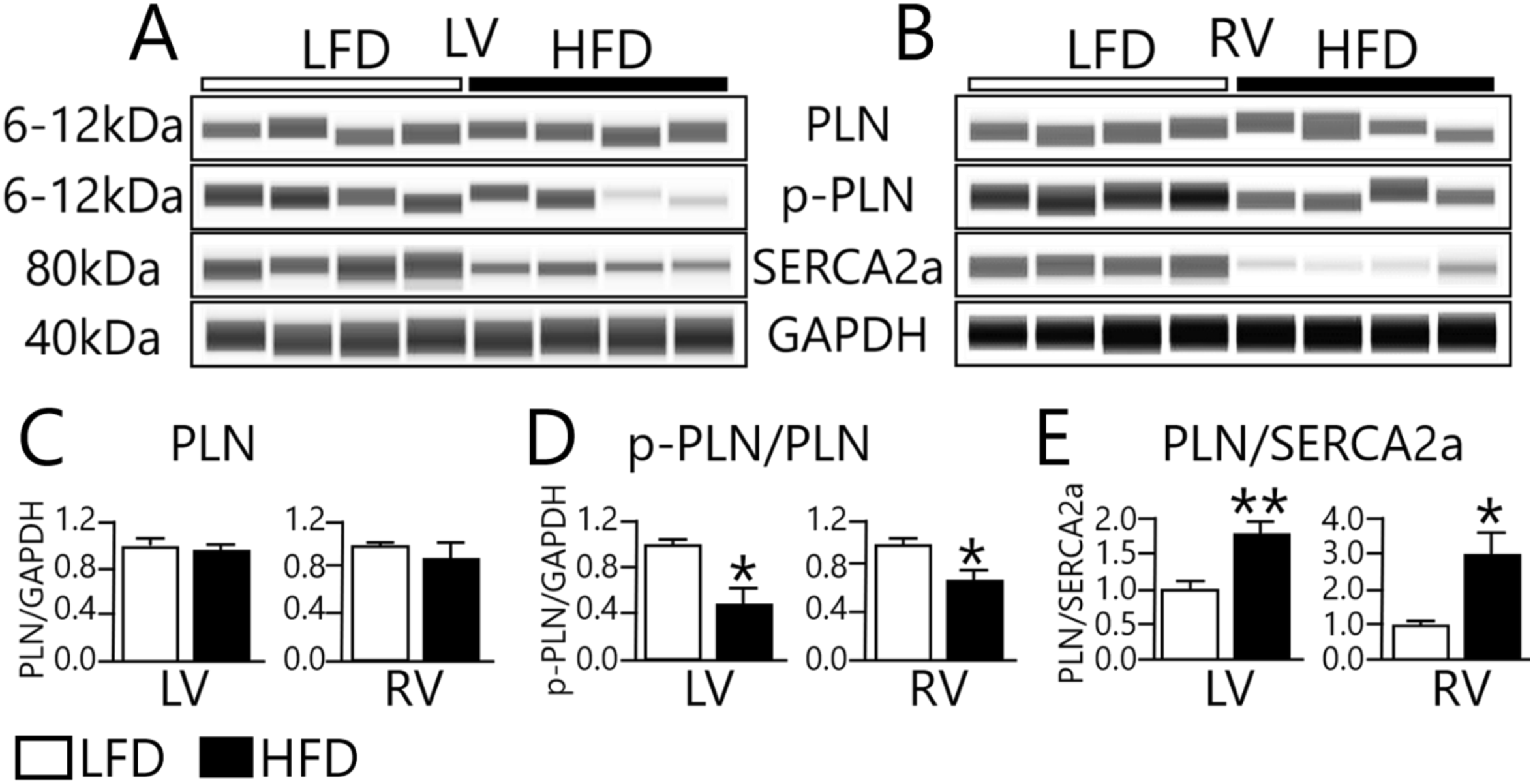
HFD alters the ventricular PLN–SERCA2a regulatory balance. (A,B) Representative automated capillary immunoblots for total phospholamban (PLN), phosphorylated PLN (p-PLN), and SERCA2a in LV and RV. (C-E). Quantification of total PLN, p-PLN/PLN, and PLN/SERCA2a, respectively. Total PLN was unchanged, whereas p-PLN/PLN decreased and PLN/SERCA2a increased in both ventricles, consistent with altered SERCA2a regulatory balance. Sample size was n=4 per group. Data are presented as mean±SEM. Statistical significance is indicated as *P*<0.05 (*) and *P<0.001 (\*\*\**).

Total PLN protein abundance was not significantly altered in LV and RV in HFD tissues (*Figure 8C*). In contrast, the p-PLN/PLN ratio decreased significantly by approximately 51% in the LV and 30% in the RV compared with LFD-fed controls (*Figure 8D*). Furthermore, the PLN/SERCA2a ratio increased significantly by approximately 79.8% in the LV and 196.6% in the RV following HFD feeding (*Figure 8E*).

### Human Heart Failure-Associated EAT Secretomes Exhibit Alterations in Leukotriene and IL-6 Trans-Signaling Components

To explore the translational relevance of leukotriene-associated inflammatory remodeling, EAT-conditioned media from patients with heart failure (HF) and nonfailing donors were analyzed for key components of the leukotriene pathway (*Figures 9A-B*). Compared with nonfailing donors, HF-associated EAT secretome exhibited significantly elevated levels of leukotriene A4 hydrolase (LTA4H; 249%), leukotriene B4 (LTB4; 37.9%), and cysteinyl leukotrienes (CysLTs; 79%) (*Figures 9C–E*). Similarly, IL-6 levels were significantly increased by approximately 410% in HF-associated EAT secretomes, whereas their soluble IL-6 receptor (sIL-6R) levels were 96.9% higher (*Figures 9G–H*). In contrast, soluble glycoprotein 130 (sgp130), an endogenous inhibitor of IL-6 trans-signaling, was markedly reduced in HF-associated EAT secretomes, with levels approximately 93.8% lower than those observed in nonfailing donors (*Figure 9I*).

**Figure 9.**
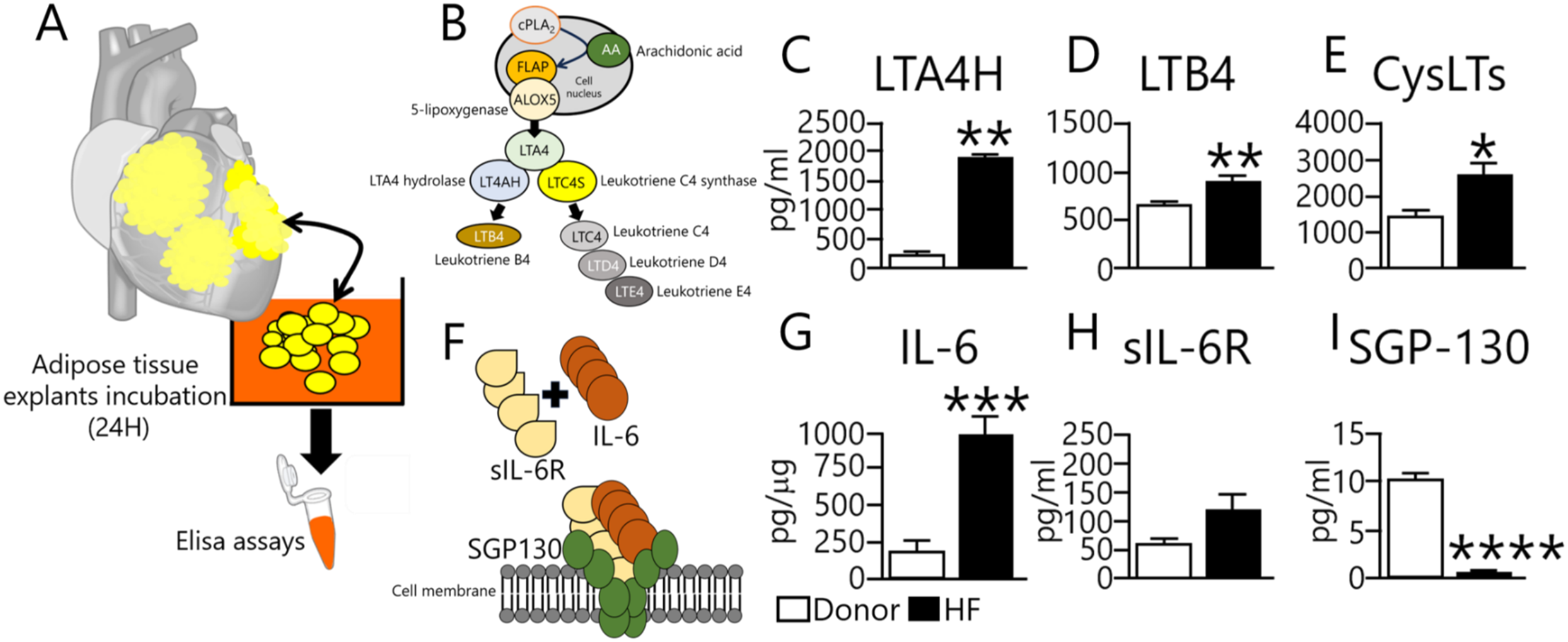
**Human heart failure-associated EAT secretomes exhibit altered leukotriene- and IL-6-associated inflammatory mediators**. (A) Schematic illustration of the preparation of epicardial adipose tissue (EAT)-conditioned media. (B) Schematic illustration of the leukotriene B4 (LTB4) biosynthetic pathway. (C–E) Levels of leukotriene A4 hydrolase (LTA4H), LTB4, and cysteinyl leukotrienes (CysLTs) in EAT-conditioned media from nonfailing donors and patients with heart failure (HF). (F) Schematic illustration of IL-6 trans-signaling involving IL-6, soluble IL-6 receptor (sIL-6R), and glycoprotein 130 (gp130). (G–I) Levels of IL-6, sIL-6R, and soluble gp130 (sgp130) in EAT-conditioned media from nonfailing donors and patients with HF. Sample sizes were n = 6 for nonfailing donors and n = 5 for patients with HF. Data are presented as mean ± SEM. Statistical significance is indicated as *P*<0.05 (\**), P<0.01 (**), P<0.001 (\*\*\**), and *P*<0.0001 (****).

## DISCUSSION

The principal finding of this study is that long-term HFD feeding in guinea pig is associated with widespread structural and molecular remodeling in both the LV and RV, involving myocardial lipid metabolism, inflammatory signaling, oxidative injury, fibrosis, and proteins regulating cardiac excitability and Ca homeostasis. Crucially, the remodeling signatures differed between ventricles, suggesting that HFD exposure produces both shared and chamber-specific myocardial responses. These findings provide a molecular framework for interpreting our previously reported HFD-associated QTc prolongation and increased susceptibility to ventricular tachyarrhythmias^14^.

### Ventricular Metabolic and Ultrastructural Remodeling

Long-term HFD feeding altered myocardial lipid-handling pathways, including increased *Dgat1* and *Dgat2* expression in both ventricles and differential regulation of CD36 between the LV and RV. These changes suggest distinct ventricular responses to excess fatty acid availability. Notably, *Lipe* expression was significantly increased in both ventricles, whereas *Acadl* expression was significantly increased in the LV but not significantly altered in the RV. Although these transcriptional changes do not directly establish altered lipid mobilization or fatty acid oxidation, they indicate metabolic remodeling consistent with the myocardial lipid stress associated with prolonged HFD exposure^18, 19^. Transmission electron microscopy further revealed mitochondrial and sarcomeric disorganization in both ventricles, with more prominent abnormalities in the LV. The coexistence of altered lipid-handling gene expression and mitochondrial ultrastructural abnormalities suggests that metabolic stress may contribute to the broader myocardial remodeling phenotype.

### Leukotriene- and IL-6-Associated Inflammatory Remodeling

An important finding was the altered expression of components of the leukotriene B4 (LTB4) pathway. HFD significantly increased *Alox5*, *Ltb4r1*, and *Ltb4r2* expression in both ventricles, accompanied by increased BLT2 protein abundance. In contrast, *Lta4h* expression was significantly reduced in the RV, indicating differential regulation of leukotriene biosynthetic and receptor-associated components. These observations are particularly relevant to our previous electrophysiological studies demonstrating that LTB4 promotes spontaneous electrical activity and early afterdepolarizations, suppresses the *I_Kr_*, and prolongs ventricular repolarization, with attenuation of these effects following LTB4 receptor inhibition^14^. The present findings extend this work by identifying HFD-associated changes in ventricular LTB4 pathway components in guinea pig heart.

Inflammatory remodeling was further supported by increased myocardial MPO activity and significant upregulation of IL-6 and IL-6R protein abundance in both ventricles. These changes occurred alongside increased oxidative-injury markers, including MDA, AOPPs, and 4-HNE-modified proteins, and reduced myocardial SOD and catalase activities. Together, these observations suggest that inflammatory and oxidative processes coexist during HFD-associated ventricular remodeling. However, whether leukotriene signaling directly contributes to IL-6 expression or oxidative injury requires further investigation.

### Myocardial Fibrosis and Electrical-Protein Remodeling

HFD feeding significantly increased Sirius Red-positive fibrosis in both ventricles, indicating adverse structural remodeling that may influence the myocardial environment for electrical impulse propagation. Increased LV *Tgf-β* expression provided additional evidence of profibrotic molecular remodeling. HFD significantly reduced Na_v_1.5 and total Cx43 protein abundance in both ventricles, which is particularly relevant in ventricular arrthymogenesis, given the established functional relationship between Cx43 and the cardiac Na-channel complex at the intercalated disc. Previous studies have demonstrated that disruption of Cx43-associated intercalated disc organization can impair Na_v_1.5 localization, reduce Na current, alter ventricular conduction, and increase susceptibility to ventricular arrhythmias^20, 21^.

These findings suggest that the reductions observed following long-term HFD exposure may represent additional molecular components of an arrhythmogenic ventricular substrate. KCNQ1 and KCNE1 abundance were also reduced, with particularly pronounced changes in the RV. Furthermore, relative Cx43 Tyr265 phosphorylation was significantly decreased in the LV. These proteins are important determinants of ventricular excitability, repolarization, and intercellular electrical coupling. Their altered abundance, together with increased myocardial fibrosis, identifies potential structural and molecular substrates relevant to electrical instability.

### Altered PLN–SERCA2a Regulatory Balance

HFD feeding was also associated with altered expression and phosphorylation patterns of proteins involved in sarcoplasmic reticulum Ca regulation. Although total phospholamban (PLN) abundance remained unchanged, the phosphorylated PLN/total PLN ratio decreased significantly in both ventricles, accompanied by increased PLN/SERCA2a ratios. This pattern is consistent with a potential increase in PLN-mediated inhibition of SERCA2a, which may slow sarcoplasmic reticulum Ca reuptake and disrupt intracellular Ca homeostasis. Such dysregulation could contribute to Ca-dependent arrhythmogenic mechanisms, including spontaneous SR Ca release, delayed afterdepolarizations, and triggered activity, thereby increasing susceptibility to ventricular arrhythmias^22, 23^.

### Translational Relevance of Human EAT Secretome Findings

Complementary analyses of human epicardial adipose tissue (EAT)-conditioned media revealed significantly elevated LTA4H, LTB4, cysteinyl leukotrienes, and IL-6 in samples from patients with heart failure compared with nonfailing donors. Soluble IL-6R levels were also higher, whereas soluble gp130, an endogenous inhibitor of IL-6 trans-signaling, was markedly reduced. These observations suggest an altered inflammatory mediator environment in heart failure-associated EAT, involving leukotriene-related pathways and components regulating IL-6 trans-signaling. Although the human findings arise from a distinct disease context and do not establish increased trans-signaling activity or a causal relationship with ventricular remodeling, they provide complementary translational evidence supporting the relevance of these inflammatory pathways to cardiac disease.

### Clinical Implications

The coexistence of metabolic abnormalities, inflammation, oxidative injury, fibrosis, and altered ion-channel, gap-junction, and Ca-regulatory protein abundance identifies a multifaceted ventricular remodeling phenotype following chronic HFD exposure. In the context of our previously demonstrated HFD-associated ventricular arrhythmia susceptibility and proarrhythmic effects of LTB4 and IL-6 signaling^14^, the present findings identify complementary molecular and structural alterations potentially relevant to obesity-associated ventricular arrhythmogenesis. The concurrent upregulation of ventricular LTB4 pathway components and IL-6/IL-6R suggests potential convergence of these inflammatory pathways, consistent with evidence that LTB4 can stimulate IL-6 production in other experimental systems ^24^. Related inflammatory mechanisms have also been implicated in adverse myocardial remodeling following myocardial infarction and in heart failure ^25–27^. Importantly, increased LTA4H and LTB4, together with elevated IL-6 and reduced soluble gp130 in human heart failure-derived EAT secretomes, support the relevance of leukotriene-associated inflammation and altered IL-6 signaling regulation in human cardiovascular disease. Together, our findings provide a rationale for investigating potential interactions between lipid mediator and cytokine signaling pathways and evaluating individual or combined targeting of LTB4 receptors and IL-6 trans-signaling as potential therapeutic strategies for obesity-associated ventricular arrhythmias.

### Study Limitations

Although increased ventricular arrhythmia susceptibility following HFD exposure and proarrhythmic electrophysiological effects of LTB4 and IL-6 signaling have been demonstrated in our previous studies ^14^, this study did not directly assess myocardial LTB4 concentrations, receptor activation, ionic currents, action potentials, conduction, intracellular Ca dynamics, or arrhythmia susceptibility. The potential interaction between LTB4 and IL-6 signaling was not directly investigated, and changes in gene expression or protein abundance do not necessarily establish corresponding functional alterations. Human EAT secretome analyses involved relatively small groups (nonfailing donors, n=6; heart failure, n=5), warranting validation in larger cohorts. Although the human EAT findings support concurrent alterations in leukotriene and IL-6-associated inflammatory pathways, their functional interactions and downstream signaling activity remain to be established. Ongoing mechanistic studies aim to determine whether these pathways contribute independently or interactively to obesity-associated ventricular arrhythmogenesis.

## Author Contributions

Md.M.R performed experiments, analyzed data, wrote the first draft, and edited, approved, and finalized the manuscript. K.A.A. analyzed data and, edited, approved, and finalized the manuscript. A.S.A. obtained funding, conceived, and designed experiments, analyzed results, and wrote the paper. All authors have read and agreed to the published version of the manuscript.

## Acknowledgements

We thank Dr. Kumar Shivam and Nadya Keweshan for technical assistance.

## Institutional Review Board Statement

Adult male and female Hartley guinea pigs were deeply anesthetized with isoflurane in accordance with the guidelines of the Declaration of Helsinki, and this study was approved by the Institutional Review Board (or Ethics Committee) (protocol:1899) and Animal Care and Use Committees of the University of Utah, conforming to NIH guidelines.

## Data Availability Statement

All the relevant data are included within the paper and the Supplemental Material.

## Declaration of generative AI and AI-assisted technologies in the manuscript preparation process

During the preparation of this manuscript, the authors used ChatGPT (OpenAI) to assist with grammar, spelling, language refinement, and reference checking. The authors reviewed and edited the AI-assisted output as appropriate and take full responsibility for the accuracy, integrity, and content of the published article.

## NONSTANDARD ABBREVIATIONS AND ACRONYMS

LTB4: Leukotriene B4
LTB4R: Leukotriene B4 receptor
sIL-6R: Soluble IL-6 receptor
LTA4H: Leukotriene A4 hydrolase
AOPPs: Advanced protein oxidation products
MDA: Malondialdehyde
4-HNE: 4-hydroxynonenal
MPO: Myeloperoxidase
SOD: Superoxide dismutase
CK-MB: Creatine kinase-MB

