## Supplemental for "Structural and Molecular Remodeling of the Left and Right Ventricles in Diet-Induced Obesity: Implications for Arrhythmia Susceptibility"

### SUPPLEMENTAL MATERIAL

#### Detailed Methods

##### Chemicals & Reagents

Thio-barbituric acid (TBA), Sulfanilamide, 1,1,3,3-tetramethoxypropane, *o*-dianisidine dihydrochloride, Potassium Iodide (KI), Trichloroacetic acid (TCA), Hydrochloric acid, methanol, and ethanol were purchased from Sigma-Aldrich (St. Louis, MO). *N*-(1-naphthyl) ethylenediamine dihydrochloride (NED) was obtained from Thermo Fisher Scientific (Waltham, MA). Acetic acid and hydrogen peroxide were purchased from Millipore (Burlington, MA). Nitric oxide standard was obtained from Sigma-Aldrich (Switzerland). All other chemicals and reagents used in this study were of analytical grade.

##### Human EAT collection, Patient Samples & Secretome Preparation

Human EAT was obtained from the left ventricle of donor hearts and heart failure patients undergoing heart transplantation at institutions comprising the Utah Cardiac Recovery Program (UCAR) and the Utah Transplant Affiliated Hospitals (U.T.A.H) Cardiac Transplant Program (University of Utah Health, Intermountain Medical Center, and the Salt Lake VA Medical Center, all in Salt Lake City). All patients were treated as recommended by clinical practice guidelines until the moment of transplant surgery. The study was conducted in accordance with the Declaration of Helsinki as revised in 2013 and with the Medical Research Involving Human Subjects Act (WMO), and was approved by the institutional review board of the University of Utah. Written informed consent was obtained from all participants. Heart Failure Donor Cohort (n=10): Chronic DCM/NICM patients (non-ischemic dilated cardiomyopathy) were recruited at the University of Utah under IRB-approved protocols. Using R version 4.3.1, 10 donors were randomly assigned into two pools: Pool A (n=5) and Pool B (n=5), ensuring statistical harmonization and covariate balancing amongst a diverse population (age, sex, BMI, protein yield, and etiology). Equal protein mass (~20µg per donor) was contributed to each pool, achieving total protein ~100–120 mg per pool. One acute cardiogenic shock case was excluded to maintain chronic DCM focus. Non-failing Donor Cohort (n=7): myocardial tissue from hearts unsuitable for transplantation due to non-cardiac reasons (infection, donor-recipient size mismatch, etc.) served as controls. The clinical characteristics of patients are listed in *Supplemental Table 4.*

We are guided by the established technique of obtaining discarded EAT heart transplant surgeries. Each left ventricle EAT explant piece (~100mg) was washed and minced in serum-free Media 199. After removal of visible blood vessels, explants were transferred to a 96 well plate and incubated in fresh serum-free culture media (100ul/well) at 37°C and 5% CO2. At 24 hours, secretome were collected, pooled, filtered (0.45µm) and stored at -80°C for measurement of released inflammatory mediators by ELISA. Protein concentration was determined by BCA assay, and all samples were normalized to 1µg/µL in PBS.

#### Animals, Diets and Animal Care

Male and female guinea pigs (200-250 g), aged 4-6 weeks, were obtained from Charles River Laboratories (Wilmington, MA, USA) and maintained under standard laboratory conditions, including controlled temperature and humidity and a 12-h light/dark cycle. Animals were housed with free access to food and water. After 2-week acclimatization period, guinea pigs were randomly assigned to two experimental groups (n = 8 per group, 4 male and 4 female). Control animals were fed *ad libitum* a low-fat diet (LFD; Research Diets Inc., New Brunswick, NJ, USA) containing 10% of total kilocalories from fat, 70% from carbohydrates, and 20% from protein, with corn starch (230 g/kg) as the primary carbohydrate source. The experimental group was fed a high-fat diet (HFD) providing 45% of total kilocalories from fat, 35% from carbohydrates, and 20% from protein. In the HFD, saturated and unsaturated free fatty acids (FFAs) accounted for 31.6% and 48.4% of fat-derived calories, respectively, whereas the LFD contained 23.5% saturated and 29.7% unsaturated FFAs. All dietary interventions were continued for 100 days (~14 weeks). At the end of the 100-day experimental period, animals were euthanized. Blood samples were collected and centrifuged at 8,000 rpm for 15 min at 4 °C to obtain serum. Heart tissues were separated and left ventricle (LV) and right ventricle (RV), were harvested, snap-frozen, and stored at -80 °C for subsequent analyses.

#### Euthanasia

Euthanasia was performed at the completion of the experimental protocol for a nonsurvival procedure. Guinea pigs were anesthetized with 5% isoflurane for induction and maintained at 2%-3% isoflurane thereafter. Oxygen was administered concurrently with isoflurane. Following confirmation of a negative toe-pinch response, the thoracic cavity was opened, and the heart was rapidly excised. Heart excision ensured euthanasia and enabled the collection of fresh, viable cardiac tissue for subsequent analyses. This procedure was performed in accordance with the standard guidelines for the euthanasia of animals.

#### Quantitative real-time Polymerase chain reaction

Guinea pig ventricular heart tissues were harvested, immediately flash-frozen in liquid nitrogen, and stored at -80 °C until analysis. Total RNA was isolated using the Zymo Research Miniprep Plus Kit (Zymo Research, Irvine, CA, USA) following the manufacturer’s instructions. Briefly, 50 mg of frozen tissue was minced and homogenized in DNA/RNA Shield using zirconium beads and a Bead Bug 6 homogenizer. RNA concentration and purity were determined using a NanoDrop Lite Plus spectrophotometer (Thermo Fisher Scientific, Waltham, MA, USA), and samples with A260/280 ratios between 2.0 and 2.2 were used for downstream analyses. Complementary DNA (cDNA) was synthesized from 400 ng of total RNA using the UltraScript cDNA Synthesis Kit (PCR Biosystems, Wayne, PA, USA). Reverse transcription was performed in a Bio-Rad CFX Opus 96 system under standard conditions (42 °C for 30 min, followed by 85 °C for 10 min). The resulting cDNA was diluted with nuclease-free water and stored at −20 °C until use. Quantitative real-time PCR was performed using gene-specific primers, with primer sequences listed in *Supplemental Table 2.*

#### Protein analysis

For immunoblotting, heart tissues were homogenized in RIPA buffer (10 volumes) containing a protease inhibitor cocktail (Sigma, St Louis, MO, USA) and phosphatase inhibitors (Boston BioProducts, Ashland, MA, USA). Homogenates were centrifuged at 12,000 × g for 15 min at 4°C, and protein concentrations were determined using the Pierce™ BCA Protein Assay Kit (Thermo Fisher Scientific, Waltham, MA) with bovine serum albumin as the standard, following the manufacturer’s instructions. Western blotting was performed using the Protein Simple™ JESS system (Bio-Techne Corporation, Minneapolis, MN). Briefly, 1-5µg of protein was mixed with Simple Western sample buffer and 5x Fluorescent Master Mix, then denatured at 95°C for 5 min. Samples, along with primary and secondary antibodies and chemiluminescent substrate, were loaded into the JESS microplate according to the manufacturer’s protocol. The microplate and capillary cartridge were inserted into the system for automated analysis. Protein expression levels were quantified using the JESS software after approximately 3 h. Antibodies used in western blot analysis and their sources are listed in *Supplemental Table 3*.

#### Transmission Electron Microscopy (TEM)

Ventricular heart tissue was cut into 1mm pieces and fixed overnight at 4°C in a solution containing 2.5% glutaraldehyde, 1 % paraformaldehyde, 100 mM sodium cacodylate buffer (pH 7.4), 6 mM $CaCl_2$, and 4.8% sucrose. Samples were washed in cacodylate buffer, post-fixed with 2% osmium tetroxide for 1 hour at room temperature. The specimens were rinsed in dH2O and incubated in saturated uranyl acetate for one hour at room temperature. Following graded ethanol dehydration and acetone treatment, tissues were infiltrated and embedded in epoxy resin and polymerized at 60°C for 48 hours. Ultrathin sections (70 nm) were collected on 200-mesh copper grids using an ultratome Leica UC 6 (Leica, Boston, MA) and counterstained with uranyl acetate for 20 min for membrane contrast followed by staining with lead citrate for 5 min. Sections were examined at 120 kV using in a JEOL JEM-1400 Plus (JEOL, Japan) transmission electron microscope equipped with a Gatan CCD camera. Tissue processing and imaging were performed by the University of Utah Electron Microscopy Core.

#### Estimation of malondialdehyde (MDA)

Malondialdehyde (MDA), a widely used marker of oxidative stress, is generated during the peroxidation of polyunsaturated fatty acids. Plasma and tissue MDA levels were quantified according to previously described methods[1, 2]. Briefly, 0.1 mL of the sample was mixed with 2 mL of TBA-TCA-HCl reagent, heated for 15 min, and then allowed to cool to room temperature. Absorbance was measured at 535 nm against a reagent blank. MDA concentrations were calculated using an MDA standard curve and corresponding equation and expressed as nmol/mL for plasma and nmol/g for tissue homogenates.

#### Estimation of nitric oxide (NO)

Nitric oxide (NO), used as a marker of oxidative stress, was quantified in plasma and heart homogenates using modified Griess-Ilosvoy reagents, following previously published protocols[3]. Briefly, plasma and liver homogenates were incubated in phosphate-buffered saline at 25 °C for 150 min to allow color development. The resulting pink chromophore was measured spectrophotometrically at 540 nm against the corresponding reagent blank. NO concentrations were calculated from a standard curve and expressed as nmol/mL for plasma and nmol/g for heart homogenates.

#### Estimation of advanced protein oxidation products (AOPP)

Advanced protein oxidation products (AOPPs) are recognized as novel markers of oxidative stress. AOPPs level in plasma and heart homogenates were quantified according to previously described methods [2, 4] }. Briefly, samples were diluted in phosphate buffer and reacted with potassium iodide and acetic acid. Absorbance was measured spectrophotometrically against a reagent blank. Chloramine-T standards exhibited linear absorbance at 340 nm over a concentration range of 0-100 nmol/mL. AOPP levels were expressed as nmol/mL for plasma and nmol/mg chloramine-T equivalents for heart homogenates.

#### Estimation of catalase (CAT) activity

Catalase (CAT) activity was measured in serum and heart homogenates as previously described[5]. Briefly, 0.1 mL of enzyme extract was added to 2.5 mL of 50 mM phosphate buffer (pH 5.0) and 0.4 mL of 5.9 mM hydrogen peroxide. The decrease in absorbance was monitored at 420 nm, and one unit of CAT activity was defined as an absorbance change of 0.01 units per minute.

#### Estimation of myeloperoxidase (MPO) activity

Myeloperoxidase (MPO) activity, a marker of inflammation, was measured in heart tissue homogenates using a previously described method[6]. Briefly, 10 μg of ventricle tissue homogenate was incubated with 0.53mM o-dianisidine hydrochloride and 0.15 mM hydrogen peroxide in phosphate-buffered saline (pH 6.0). The change in absorbance was monitored at 460nm, and MPO activity was expressed as units per mg protein.

#### Enzyme-Linked Immunosorbent (ELISA) assay

Human Leukotriene A4 Hydrolase (LTA4H), Leukotriene B4 (LTB4), Cysteinyl Leukotriene, Interleukin 6 (IL-6), soluble IL6 receptor (sIL-6R) and IL-6 Receptor gp130 and guinea pig Creatine kinase-MB (CK-MB) and Superoxide dismutase (SOD) activity in serum and heart tissue homogenates levels were measured by ELISA kits according to the manufacturer’s instructions. Secretome, plasma samples and heart tissue homogenates prepared in phosphate-buffered saline were incubated with the assay reagents, and changes in absorbance were recorded at 450 nm using a microplate reader. Individual activity was quantified by comparison with a standard curve generated using the provided standards. ELISA kit used in the analysis and their sources are listed in *Supplemental Table 4.*

#### Histopathological examination

Ventricular heart tissues were cut into small pieces and fixed in neutral buffered formalin, followed by dehydration through graded ethanol solutions and clearing in xylene. The tissues were then embedded in paraffin, and 5-μm sections were cut using a rotary microtome and mounted on glass slides. Sections were stained with hematoxylin and eosin to assess tissue morphology and tissue structure. Hematoxylin & Eosin, Sirius Red and Masson Trichrome staining were performed to evaluate collagen deposition and fibrosis, respectively. Images were captured at 20× magnification using EVOS™ XL Core Imaging System, fixed stage (Thermo Fisher Scientific, Waltham, MA, USA).

#### Statistics

Data are presented as mean ± standard error of the mean (SEM). Statistical analyses were performed using GraphPad Prism 10 (GraphPad Software, San Diego, CA, USA). Comparisons between two independent groups were conducted using an unpaired two-tailed Student’s t-test. One-way or two-way analysis of variance (ANOVA) was followed by Tukey’s post hoc test for multiple comparisons. $P < 0.05$ was considered statistically significant.

**Supplemental Table 1. Primers are used for the polymerase chain reaction.**

| Target gene | Forward Sequence | Reverse Sequence |
| --- | --- | --- |
| Cpt1 | CAGGAGCAATCTGAACCCTCA | AGGAGTTGATCCCGGACAGA |
| Ltb4r2 | CCGTACCACGCAGTAAACCT | ACACGTAGAGCACAGGGTTG |
| Ltb4r1 | CAACCTAGGCCTCACCCTGG | GGGAGGCTGCACGAGTTGTA |
| Lta4h | GTAGCCTATTCCTCGGTGCC | CAGGAAAACCTCTGGTCCCC |
| Acadm | CGCATATCCTGTGGCCCTAAT | ACAACAGGCATTTGCCCCAA |
| Lipe | AGGGAAATGGCAACGGTGGA | TTGGGTAGTGGGTTCCTGCG |
| Acadl | AAACGTCTGGACTCTGCCAC | TGCTGAAGCTGGTGCAGGTC |
| Pparα | AAAAGCCGAAGTCCTCACCT | GTGGATGACGAAAAGCGGATG |
| CD36 | TTCTAGAAGCTGGTAGATTTCCAAT | CTGTGTGGTACGGCTCAACA |
| Alox5 | GTACTGGCTGCACGATGACT | CGGTGCTGCTTGAGAATGTG |
| Acox1 | CGCCCAGAGATCGAAAACAAG | GATAGCCGCCTCATAACGCT |
| Dgat2 | CTCGCTCGTTGGTCTTCGGT | TGCTGAAGCTGGTGCAGGTC |
| Dgat1 | GTCCATCACTCCAGTGGGTTC | GTCAGGTTGTCTGGGTAGCG |
| IL-6 | AACGGTGCCTGTATTCTGGG | GGGTCGGGCTTCAAGATGTTA |
| Tgf-β | CTATTGCTTCAGCTCCACGG | AGAAGTTGGCATGGTAGCCC |
| Pnpla2 | CCAGGACAGCTCCACCAACA | GCCTTGGAGAGGCGGTAGAG |
| Il6 | CTGCACAAGTTCAGCACGAC | GACAGCCTGGTAAACTCGCA |
| Rpl32 | AAGGGCCAGATCTTGATGCC | TTGCGGTTCTTGGAGGAGAC |
| Ppia | AGGCTATGGAGCGTTTTGGG | GCAGAGATGACAGGGCGTTT |

### Supplemental Table 2. Antibodies used in western blot.

| Antibody | kDa | Species | Source |
| --- | --- | --- | --- |
| BLT1 (LTB4R1) | 38 | Rabbit | Invitrogen (PA5-90191) |
| BLT2 (LTB4R2) | 38 | Rabbit | Cayman (120124) |
| 4-hydroxynonenal (4-HNE) | 75 | Mouse | Invitrogen (MA5-27570) |
| IL-6 | 24 | Rabbit | Proteintech (21865-1-AP) |
| IL-6R alpha/CD126 (E5B3P) | 80 | Rabbit | Invitrogen (18935S) |
| Nav1.5 | 210 | Rabbit | Proteintech (23016-1-AP) |
| KCNQ1 | 80 | Rabbit | Alomone (APC-022) |
| KCNE1 | 20 | Rabbit | Invitrogen (PAS-106872) |
| Connexin 43 (Cx43) | 43 | Mouse | Invitrogen (13-8300) |
| Phospo-Connexin 43 (Tyr265) (pY265-Cx43) | 43 | Rabbit | Invitrogen (PA5-37584) |
| Phospholamban (PLN) | 6-12 | Mouse | Invitrogen (MA3-922) |
| p-Phospholamban (p-PLN) | 6-12 | Rabbit | Invitrogen (8496S) |
| Serca2 ATPase (SERCA2a) | 80 | Mouse | Invitrogen (MA3-919) |
| GAPDH | 42 | Mouse | Santa Cruz |

### Supplemental Table 3. ELISA kits used in analysis.

| Kit | Catalog # | Company |
| --- | --- | --- |
| Human LTA4H ELISA Kit | EH308RB | Thermofisher Scientific, Waltham, MA |
| LTB4 ELISA kit | ADI-900-068 | Enzo Life Science, Farmingdale, NY |
| Cysteinyl Leukotriene ELISA kit | ADI-900-070 | Enzo Life Science, Farmingdale, NY |
| Human IL-6 Instant ELISA Kit | BMS213INST | Thermofisher Scientific, Waltham, MA |
| IL-6 Receptor (Soluble) Human Instant ELISA Kit | BMS214INST | Thermofisher Scientific, Waltham, MA |
| Human sIL-6ST/gp130/CD130 ELISA Kit | EHIL6ST | Thermofisher Scientific, Waltham, MA |
| Guinea pig CKMB (Creatine Kinase MB Isoenzyme) ELISA Kit | RBT-RE3048GP | Diagnocine LLC, Hackensack, New Jersey |
| Superoxide Dismutase (SOD) Colorimetric Activity Kit | EIASODC | Thermofisher Scientific, Waltham, MA |

### Supplemental Table 4. Patient and donor characteristics.

| Clinical characteristics | Heart failure patients | | Donor hearts | |
|---|---|---|---|---|
| | **Mean ± SD (range)** | **Percentage** | **Mean ± SD (range)** | **Percentage** |
| **Total** | 10 | | 7 | |
| **Sex** | | | | |
| Male | 6 | 60% | 4 | 57% |
| Female | 4 | 40% | 2 | 29% |
| NA | | | 1 | 14% |
| **Age (years)** | 52±19 (20-69) | | 48±17 (21-62) | |
| **Body Mass Index** | 29.3±5.5 (20.1-38.2) | | 28.5±12.7 (19.5-54) | |
| **B-type natriuretic peptide** | 645.1±535.5 (54-1447) | | NA | |
| **Left ventricle ejection fraction percentage** | 19.9±5.8 (10-27) | | NA | |
| **LVAD support** | | | | |
| With | 5 | 45% | NA | |
| Without | 6 | 55% | NA | |
| **Cardiomyopathy** | | | | |
| Idiopathic dilated | 7 | 66% | NA | |
| Genetic dilated | 2 | 18% | NA | |
| Familial dilated | 1 | 1% | NA | |
| Non-ischemic | 1 | 1% | NA | |
| **Comorbidities** | | | | |
| Drug use | 1 | 1% | 0 | 0% |
| Sleep apnea | 2 | 18% | 0 | 0% |
| Ischemic stroke | 1 | 1% | 0 | 0% |
| Chronic kidney disease | 2 | 18% | 0 | 0% |
| Hypertension | 3 | 27% | 3 | 27% |
| Hyperlipidemia | 3 | 27% | 1 | 1% |
| Obesity | 2 | 18% | 1 | 1% |
| Type 2 diabetes | 1 | 1% | 0 | 1% |
| Vascular disease | 1 | 1% | 1 | 0% |
| Arrhythmias | | | | |
| Atrial | 3 | 27% | 0 | 0% |
| Ventricular | 1 | 1% | 0 | 0% |
